# Repeat Mild Traumatic Brain Injury Induces Cognitive Deficits and Sex-Dependent Effects on Social Behavior in California Mice

**DOI:** 10.64898/2026.12.04.771485

**Authors:** Hoda K. AbouEich, Vienna B. Spezza, Sophia M. Wright, Jaden H. Sharief, Ariel Padovitz, Brian C. Trainor, Gene G. Gurkoff

## Abstract

Repeat mild traumatic brain injury (rmTBI) can exacerbate behavioral dysfunction and worsen histological pathologies as compared to a single mild TBI. rmTBI can also present with co-morbidities including psychosocial stress and emotional dysfunction. In the current study, we adapt an existing 5x closed head mild injury paradigm using the controlled cortical impact device (CCI), with each injury separated by 48 hours, and evaluate chronic behavioral effects on social approach, vigilance, problem-solving, and recognition memory in California mice (*Peromyscus californicus*). This socially monogamous species has become an important model species for studying the effects of social stress in both males and females. In this study, female and male California mice received rmTBI or sham injury, with a significant effect of injury on righting reflex and weight loss observed. Two months later mice were tested on a social interaction task, puzzle box to assess problem-solving, and novel object recognition to assess recognition memory. Female California mice with rmTBI had significant social deficits, and both female and male rmTBI California mice had a chronic recognition memory deficit. Problem solving was not impaired in rmTBI California mice in males or females. Interestingly, rmTBI increased aggression within the home cage in male mice. Together, this study (1) illustrates chronic social and cognitive behavioral deficits after rmTBI and (2) supports the use of California mouse as a novel rmTBI model system.

## Introduction

In the United States, an estimated 3.2 million individuals suffer from mild (and repeat mild) TBI symptoms ^1^. Mild TBI is often characterized as patients who present with a Glasgow Coma Scale (GCS) score of 13-15^2, 3^ and, while many patients recover, others experience chronic deficits across multiple cognitive domains^4, 5^, including memory^6, 7^, learning^5^, and executive function^5, 8^, as well as emotion^5^, including aggression^9, 10^, anxiety^11, 12^, and depression^12, 13^. Mild TBI frequently occurs in the background of psychosocial stress, and this is especially true in contexts such as intimate partner violence, sports, or the military^14–16^. Clinical data suggest that repetitive mild TBI (rmTBI) results in worse outcomes as compared to a single injury, particularly in the cognitive^17^ and emotional^18^ domains, supporting its use as a model that more closely captures the cumulative neurological consequences of repeat head trauma. rmTBI is also particularly relevant to the military population, with 10-60% of service members reporting at least one subsequent TBI during their service^19^. In a large cohort of active-duty personnel, the prevalence of post-concussive symptoms increased with the number of lifetime TBIs^20^, supporting the importance of studying cumulative injury in populations in repeated exposure.

There are few evidence-based approaches for treating TBI symptoms, and even fewer models have been developed to assess the combination of psychosocial stress on TBI behavioral outcomes. There is growing evidence that psychosocial stress coinciding with TBI can exacerbate symptoms^2^. For example, a study of more than 100,000 US veterans found that patients with a history of TBI had a significantly higher prevalence of post-traumatic stress disorder (PTSD) symptoms^21^. While there have been studies addressing how psychosocial stress interacts with TBI to affect brain function or behavior, such as the combination with of TBI with restraint stress^22–24^, foot-shocks^25, 26^, or predator odor^27^, these studies are not designed to see how injury might alter physiologic responses to these stressors alone. Also, while these approaches generate strong neuroendocrine responses, they have low external validity as they do not resemble the types of stressors that humans (or even rodents) experience in the external environment. California mice (*Peromyscus californicus*) differ from domesticated mouse and rat lines in that males and females form monogamous pairs that defend joint territories. The relatively high aggression levels of male and female California mice facilitated the development of a social defeat model in which both sexes can be studied readily^28–30^. In this model, a social stressor, such as social defeat, generates robust physiological and behavioral responses where both male and female mice will avoid interacting with a novel cage mate and with little to no habituation.

We hypothesize that rmTBI will alter how California mice interact in a social setting, with injured animals demonstrating an aberrant social stress response and avoiding novel interactions. In this study, female and male California mice received 5x closed head^27, 31–33^ or sham injury and were tested for chronic outcomes (>2 months) including social tasks (approach and vigilance) as well as for cognitive outcomes (puzzle box and novel object). Not only will these data provide much needed insight into the effects of TBI on social stress, but if successful California mice could play a critical role in evaluating an externally valid intersection between stress and rmTBI on social and cognitive behavioral phenotypes.

## Methods

### Animals

All animals were bred in-house and communally housed (2-4 mice/cage) with same sex cagemates. Cages had Sani-Chips bedding with cotton nestlets in clear polypropylene cage and *ad libitum* access to water and food (Harlan Teklad, 2016). The vivarium was temperature, humidity, and light-controlled (14L:10D light cycle). A total of 56 California mice (female *n =* 27; male *n =* 26) were included in the study. Mice were randomly selected for rmTBI (*n =* 15 females*; n =* 13 males) or sham injury (*n =* 12 females; *n =* 13 males). All procedures were approved by the University of California, Davis Institutional Animal Care and Use Committee (IACUC). Experiments were run by investigators blinded to experimental groups.

### Repeat Mild Traumatic Brain Injury

Mice underwent a 5x closed head rmTBI paradigm using the controlled cortical impact (CCI) device^27, 31–33^ (Custom Design and Fabrication, Sandston, Virginia). On days 0, 2, 4, 6, and 8, animals were deeply anesthetized with 5% isoflurane, their heads were shaved, and animals were placed on a heating pad to maintain their body temperature of 37 C while a surgical plane of anesthesia was maintained at 2-3% isoflurane. Animals were then placed in a stereotaxic frame. The CCI piston (round metal impactor tip, 5 mm diameter) was extended and positioned 3 mm behind the ear canal (Fig 1A). Anesthesia was then removed for 15 seconds, and the piston was fired at 5 m/s velocity and 2.0 mm depth with a dwell of 200 ms. Sham controls were similarly placed in the stereotaxic frame with anesthesia duration controlled to match TBI-injured mice (Supplementary Fig 1A), but the piston was not fired. Immediately following sham or TBI, mice received 5 mg/kg carprofen (s.c.) and were placed in an empty cage to recover from the anesthesia and injury. Time to recover the righting reflex was recorded. On subsequent days, animals also received 0.9% sodium chloride s.c. as needed for weight loss and hydration and 5 mg/kg doses of carprofen as needed for pain. Animals received additional carprofen and/or 0.9% sodium chloride if the animal continued to lose weight. Once the animal started gaining weight, treatment with carprofen and saline was discontinued. Overall, rmTBI mice received more additional carprofen injections as compared to sham controls, and males overall received more injections as compared to females (8% female sham, 33.3% female rmTBI, 26.7% male sham, 84.6% male rmTBI) within two weeks following the initial injury. Following injury, animals were monitored daily for changes in weight and fighting behaviors, typically characterized as tail wounds identified during daily checks by animal care staff. There was no TBI-related mortality. After the 2-week monitoring period, all animals were checked daily as part of normal husbandry protocols.

**Figure 1.**
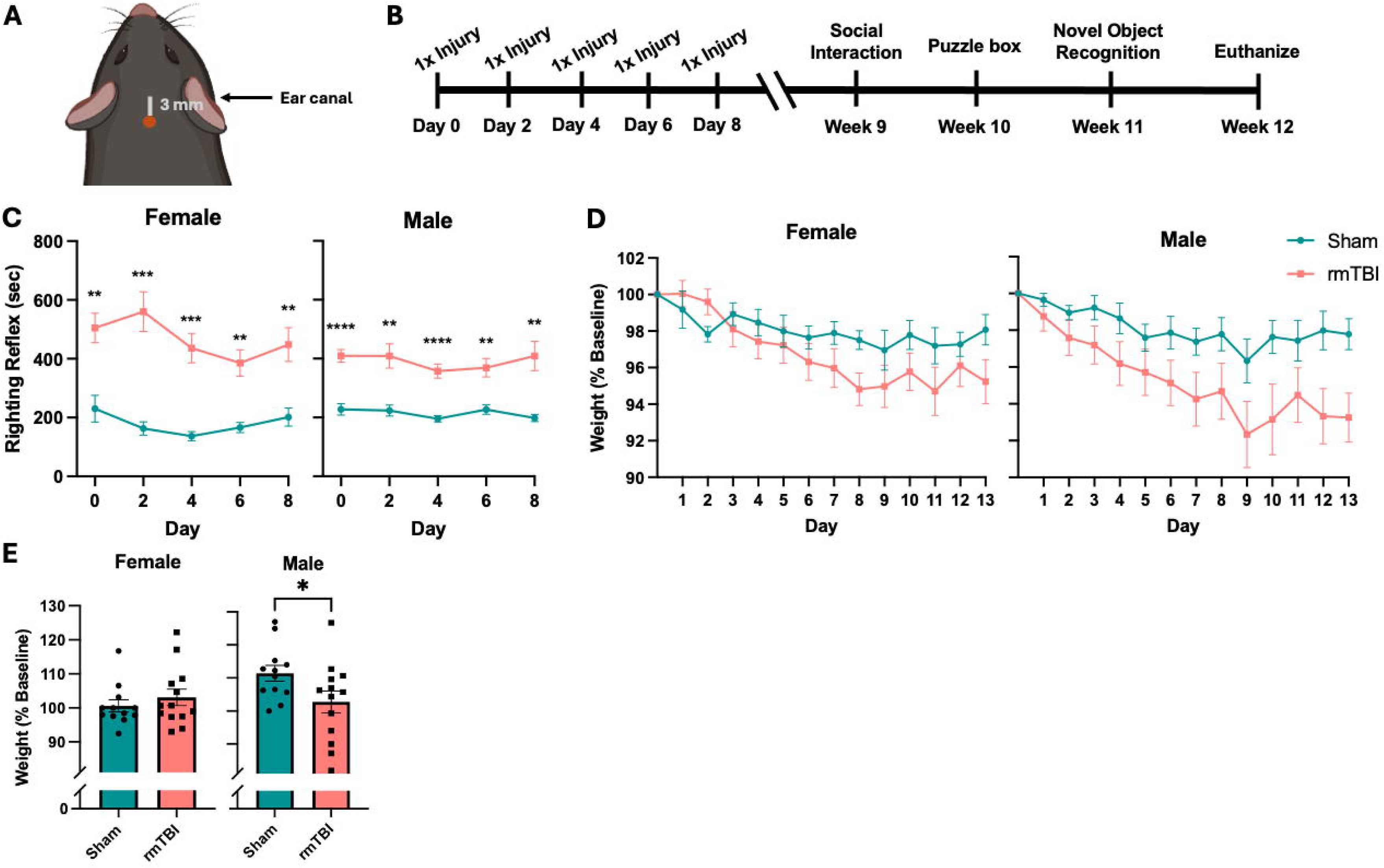
rmTBI causes an acute injury phenotype in female and male California mice. (A) Schematic of location of injury (orange circle). (B) Experimental timeline. (C) Female and male rmTBI mice had significantly longer righting reflex times as compared to sham controls on all injury days. (D) Female and male rmTBI mice have a trend in weight loss. *Mixed-effects analysis.* (E) At time of perfusion 12 weeks after initial injury, male shams weighed significantly more than rmTBI, though no differences were seen in females. *Welch’s t-test. *p<0.05, **p<0.01, ***p<0.001. All graphs are mean* ± SEM.

### Social Interaction

Social interaction was assessed 9 weeks post-injury. Briefly, animals were placed in a rectangular white box (90.17 x 62.23 x 54.61 cm) in a 3 phased test, each phase lasting 3 minutes. In the open field phase, the box was empty. Total distance travelled and time spent in the center of the arena were quantified. The second trial was an acclimation phase, during which an empty wire cage (22.86 x 19.69 x 17.78 cm) was placed on the right wall of the arena. Time spent in the interaction zone near the empty cage, characterized as 8 cm (approximately one body length), was assessed. For the third trial, a novel age-matched same-sex target mouse was placed in the wire cage, and social interaction was quantified by recording time spent in the interaction zone (around the target mouse). Social vigilance was quantified as time spent outside of the interaction zone while oriented towards the target mouse. ANY-maze was used to analyze open field behavior while the acclimation and interaction phases were scored with SLEAP. Mouse positions were tracked with SLEAP following a top-down approach where a centroid model was first used to locate the mouse in each frame, and then a centered-instance model was used to predict each body part on a crop of the frame centering the identified mouse. Both models used a U-Net backbone to track four points: nose, body center, tail base, and tail tip.

The training set was made up of 1,030 labeled frames from all four treatment groups (male/female, control/rmTBI) and all three stages (open field, acclimation, and interaction). Of these, 10% were held out for validation. Models were trained for up to 100 epochs, with a batch size of 8. Augmentation was applied through random rotation (±180°), scaling (0.9 - 1.1), contrast (0.7 - 1.4), and brightness (0.7 - 1.3). These models were applied to all 156 videos, with predictions restricted to one mouse per frame and a peak confidence threshold of 0.1 was used. On the validation frames, the median body part localization error was 1.2 pixels (around 0.3cm). Videos from all three phases of the social interaction were excluded from one mouse due to a hardware malfunction.

### Puzzle Box

On week 10 after injury, mice were tested in the puzzle box^34^. The puzzle box apparatus consists of two chambers: one chamber is uncovered and brightly lit (38 x 32 x 34 cm; Fiet Electric bulb, 2700K, 300 lumens) and the second chamber is smaller (30 x 32 x 34 cm), unlit, and covered by opaque plexiglass. A small opening (5 x 6 cm) connects the two chambers. The task leverages the well-described rodent preference for a dark compared to a light environment. The behavioral paradigm occurs across 3 consecutive days. On day 1, mice were given 3 trials where they were placed in the brightly lit chamber of the puzzle box. Latency to go through the hole to the dark chamber was recorded. If a mouse did not go through the hole to the dark chamber after five minutes, the trial was ended and the mouse was removed from the box. On day 2, memory retention was tested by having the mice repeat the same task. This trial also serves to reinforce the relationship between the two chambers. On day 3, EnviroDri (approximately 4 grams) was placed in the hole for each trial, blocking the mouse’s entry to the dark chamber. The mouse was allowed 5 minutes to move the EnviroDri and enter the dark side of the apparatus. If after 5 minutes the mouse was unsuccessful, the obstacle was moved halfway out of the hole and mice were allowed 2 additional minutes to solve the trial. This was repeated for 3 trials, with latency to go through the hole quantifying problem solving on day 3.

### Novel Object Recognition (NOR)

The ability to distinguish a novel object was assessed 11 weeks post-injury. Animals were placed in a white box (38 x 32 x 34 cm) for 10 minutes to habituate to the environment and then removed. Two identical objects were then placed in the box. Animals were returned to the apparatus for 10 minutes and allowed to investigate the objects. After 10 minutes mice were removed from the arena and placed in their home cages for 3 hours. Following this 3-hour inter-trial-interval, animals were returned to the box with one familiar object and one novel object for 5 minutes. Objects were randomized for which pair was presented during familiarization and for which side the novel object was introduced on. Time spent interacting with the objects during the familiarization and testing phases were recorded, and the percentage of interaction time spent with the novel object was calculated. Animals that did not interact with the objects for at least 10 seconds during either familiarization or test were excluded.

### Aggression

Aggression was estimated by the presence of tail wounds detected by animal care staff during daily health checks^35^. If a tail wound was detected, the date was noted and males were rehoused two mice per cage with a perforated cage divider that divided the cage in half and allowed visual, auditory, and physical contact with the cagemate. If a tail wound was detected, the date was noted and males were rehoused two mice per cage with a perforated cage divider that divided the cage in half and allowed visual, auditory, and physical contact with the cagemate. A survival analysis was run based on the number of days that elapsed post-TBI before a tail injury was detected. Tail wounds were only detected in males, consistent with a previous study in California mice^35^. Male mice were housed with partial dividers which were previously demonstrated to reduce the frequency of tail wounds caused by aggression in California mice^35^. Three male mice (2 sham and 1 rmTBI) were euthanized before behavioral testing.

### Statistical Analysis

GraphPad Prism (Version 11) was used for statistical analysis and graphing. ANY-maze (Version 4, Stoelting Co., Wood Dale IL) was used for animal tracking during the open field phase while SLEAP (Version 1.6.5) was used for mouse tracking on the acclimation and social interaction. All behaviors were scored by experimenters blinded to experimental groups. A repeated measures ANOVA was used to test the effect of injury on righting reflex across each of the five injuries. A mixed-effects model was used to compare change in weight from baseline (% baseline weight). A t-test was used to compare open field and social interaction between rmTBI and sham mice. Puzzle box latency data were first log transformed. For Day 1 and Day 3 data were analyzed using two-way repeated measures ANOVA using the three trials as a within-subjects factor and sex and rmTBI as between-subjects factors. For the single trial on Day 2 we used 2-way ANOVA. For the NOR task, to test the hypothesis that group performed differently from chance, a Wilcoxon Signed Rank test was used to compare average group performance to 50%. Male and female tail wound data were analyzed separately using Mantel-Cox survival analysis to detect effects of rmTBI^35^.

## Results

### rmTBI causes an acute injury phenotype in female and male California mice (***Fig 1***)

Righting reflex was recorded following each injury, and weight was recorded daily for 2 weeks and again at time of perfusion. Female (F (1, 25) = 44.77, *p*<0.001) and male (F (1, 25) = 71.85, *p*<0.001) righting times show a significant main effect of group, suggesting that rmTBI mice had significantly longer righting times as compared to shams on all injury days, though righting times were not cumulatively increased following multiple injuries for female (F (3.056, 69.52) = 1.336, *p*=0.2697) or male (F (3.102, 77.55) = 0.5355, *p*=0.6653) mice (Fig 1C). Weight was evaluated using a mixed-effects model comparing group by day. In females, no difference between group (F (1, 25) = 1.159, *p*=0.2920) was observed, but there was a significant main effect of day (F (4.355, 108.2) = 11.06, *p*<0.001), and an interaction between group and day (F (4.355, 108.2) = 3.232, *p*<0.05). In males a significant difference between group (F (1, 25) = 4.645, *p*<0.05) and day (F (3.917, 97.92) = 12.70, *p*<0.001) was observed, but no interaction between group and day (F (3.917, 97.92) = 2.444, *p*=0.0528). Overall, weight data over the first two weeks post-injury suggest a trend in weight loss across both females and males (Fig 1D). Weight on day of euthanasia 12 weeks following injury suggest that male rmTBI weigh significantly less shams (*p*<0.05), though no differences were observed in females (Table 1; Fig 1E). Together, righting reflex and weight data suggests an acute injury phenotype of rmTBI characterized by increased righting time and weight loss as compared to sham controls.

**Table 1.** Weight pre- vs post-injury.

|  |  | **Pre-injury (Week 0)** |  | **Post-injury (Week 12)** |  |
| **Sex** | **Group** | **Mean (g)** | **SEM** | **Mean (g)** | **SEM** |
|---|---|---|---|---|---|
| Female | Sham | 36.52 | 1.674 | 36.62 | 1.578 |
| Female | rmTBI | 32.48 | 1.286 | 33.46 | 1.466 |
| Male | Sham | 36.38 | 1.499 | 40.41 | 1.567 |
| Male | rmTBI | 35.99 | 1.412 | 36.52 | 0.844 |

### rmTBI causes social avoidance in female but not male California mice (***Fig 2***)

At 9 weeks following the last injury, female and male California mice were evaluated on an open field and social interaction task. During the first phase of training, female and male rmTBI mice traveled the same total distance as compared to sham controls in the open field (Fig 2C). In females, there was no difference in either the total distance traveled in the center (Fig 2D) or total time in the center (Fig 2E). However, there was a significant increase in distance in the center for males (*p*<0.05; Fig 2D) without a concomitant increase in time in the center (Fig 2E). Interestingly, both female and male rmTBI mice spent the same amount of time in the center as compared to shams (Fig 2E). In the second phase, with the addition of an empty cage, rmTBI mice spent the same amount of time investigating the empty cage as compared to sham controls, suggesting that sham and rmTBI similarly recognized and explored the change in environment (Fig 2F). In the third phase we observed a significant main effect of group on social approach (F (1, 48) = 4.66, *p*<0.05, Fig. 2F) and although the sex*treatment interaction term was not significant planned comparisons revealed that rmTBI females showed less social approach (*p*=0.02, Cohen’s d= 0.99) than controls while there was no difference between rmTBI and control males (*p*=0.49, d=0.26; Fig 2G). There were no significant differences in social vigilance across females or males (Fig 2H) with animals spending similar amounts of time away from but oriented to the novel mouse. Therefore, while there was no effect of injury on the ability of a mouse to explore a novel environment or empty cage, injured female mice had a significant reduction in time spent with a novel mouse demonstrating a deficit in social approach.

**Figure 2.**
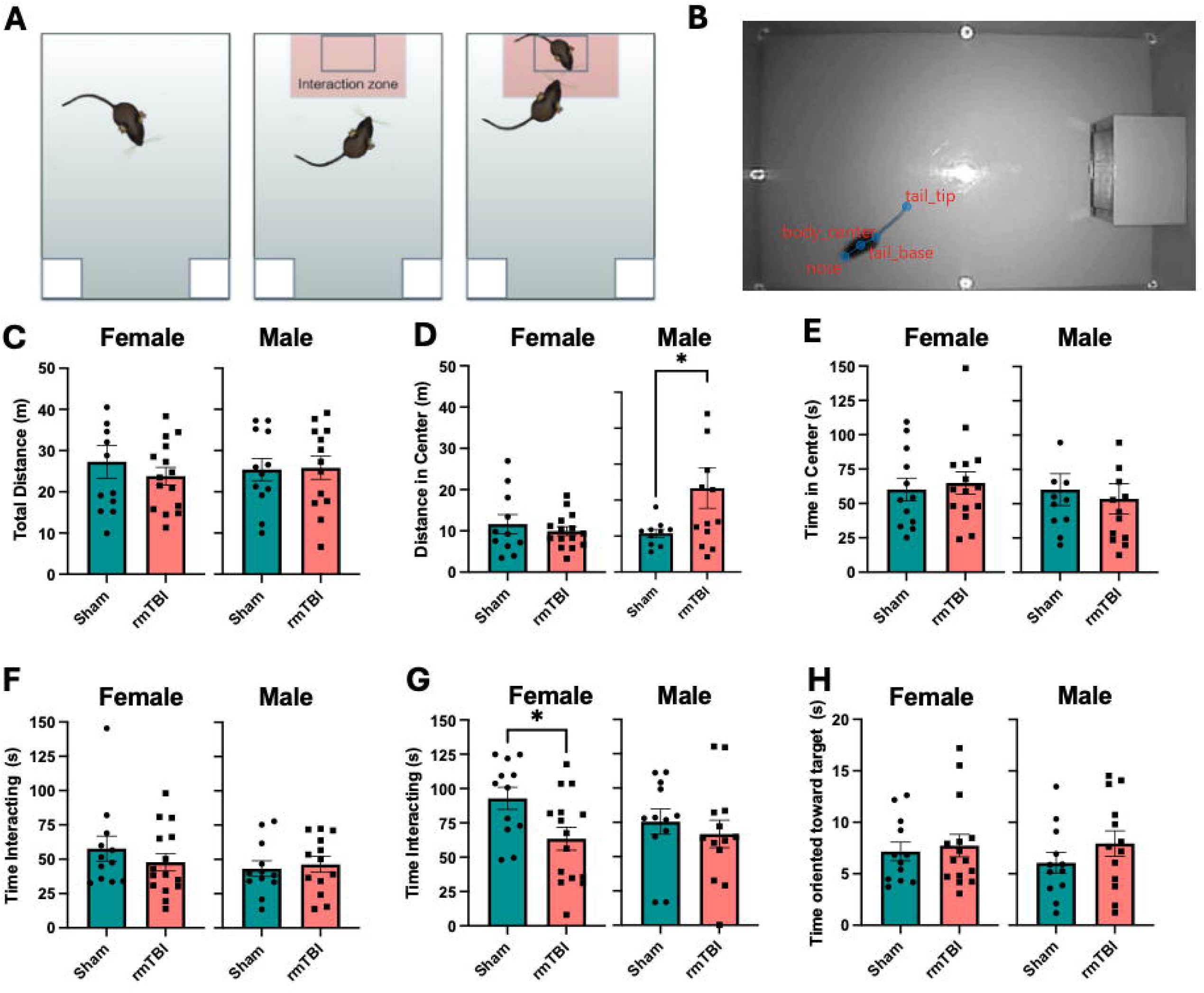
rmTBI causes chronic behavioral deficits in female and male California mice. (A) Social interaction behavior schematic. (B) SLEAP machine learning animal tracking schematic. (C) Female and male rmTBI mice traveled the same total distance as compared to shams during the open field task. (D) Female rmTBI mice traveled the same distance in the center as sham controls during the open field task. Male rmTBI mice traveled significantly more in the center as compared to sham controls during the open field task. (E) Female and male rmTBI California mice spent the same amount of time in the center as compared to shams in the open field task. (F) Female and male rmTBI California mice spent similar time in the interaction zone with the empty cage as compared to sham controls during the acclimation phase. (G) During the social interaction phase, female rmTBI mice spent significantly less time interacting with a novel mouse, though no differences were observed in male mice. (H) During the social interaction phase, female and male rmTBI spent the same amount of time oriented toward the target mouse as compared to shams. *Welch’s t-test. *p<0.05, **p<0.01, ***p<0.001. All graphs are mean* ± SEM.

### rmTBI does not impair problem solving in female and male California mice (***Fig 3***)

At 10 weeks following injury, female and male California mice were evaluated for executive function using the Puzzle Box task. On day 1 of the task, repeated measures ANOVA identified a three-way interaction between trial, treatment and sex interaction (F (2, 94) = 3.54, *p*<0.05). Specifically, in females, both sham and rmTBI mice showed decreases in latencies across the three trials (F (2, 46) = 4.9, *p*=0.01) with rmTBI females showing shorter latencies overall (F (1, 23) = 5.37, *p*<0.05) while in males, there was a non-significant trend for a treatment x trial interaction (F (2, 48) = 2.59, *p*=0.08). On day 2, there were no group differences in latencies to enter the dark chamber. On the day 3 puzzle trials, when an obstacle was placed in front of the hole, all groups showed significant decreases in latency (F (2, 94) = 34.2, *p*<0.001) with no group differences (Fig 3B).

**Figure 3.**
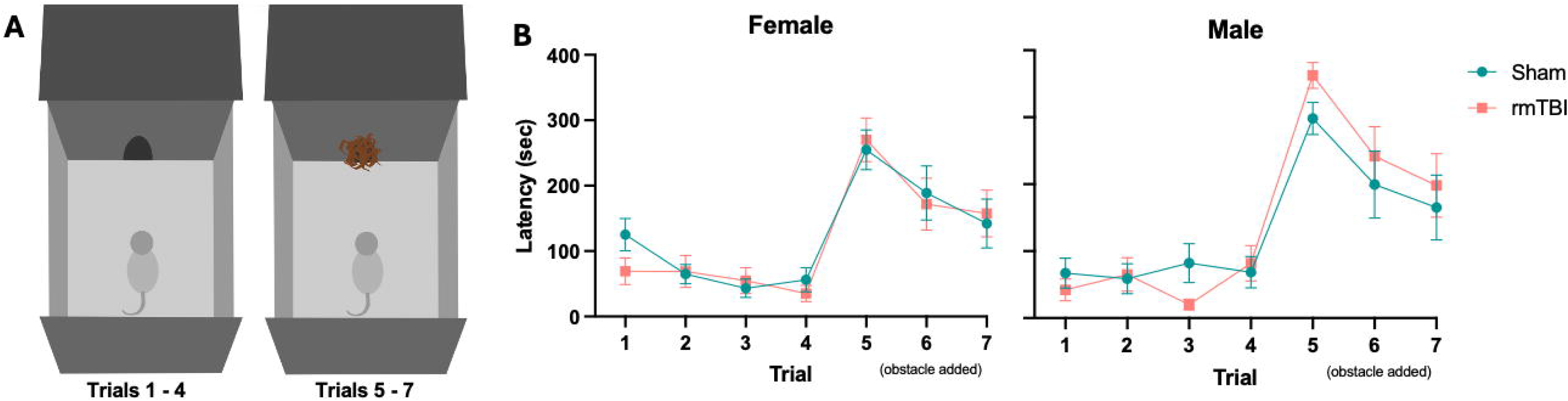
rmTBI does not cause chronic problem-solving deficits in female and male California mice. (A) Puzzle box schematic. Puzzle Box setup for the learning phase on days 1 and 2 (left). Puzzle Box setup for the problem-solving phase on day 3, with the addition of the EnviroDri obstacle (right). (B) rmTBI female and male California mice had the same latency to escape to the dark chamber as compared to sham controls. Two-Way Mixed-Model *Repeated Measures ANOVA on days 1 and 2. *p<0.05, **p<0.01, ***p<0.001. All graphs are mean* ± SEM.

### rmTBI cause a recognition memory deficit on the NOR task in female and male California mice (***Fig 4***)

At 11 weeks after injury, mice were evaluated on the NOR task. There was no effect of sex or group detected during familiarization as all mice spent the same amount of time exploring the objects (Fig 4B). Both female (57.16 ± 2.48 seconds, *p*<0.05) and male (60.71 ± 3.41 seconds, *p*<0.01) sham mice significantly preferred the novel object, whereas both female (50.46 ± 4.66 seconds, *p*=0.92) and male (49.04 ± 4.83 seconds, *p*=0.85) rmTBI mice could not differentiate between the objects, indicating a chronic recognition memory deficit (Fig 4C).

**Figure 4.**
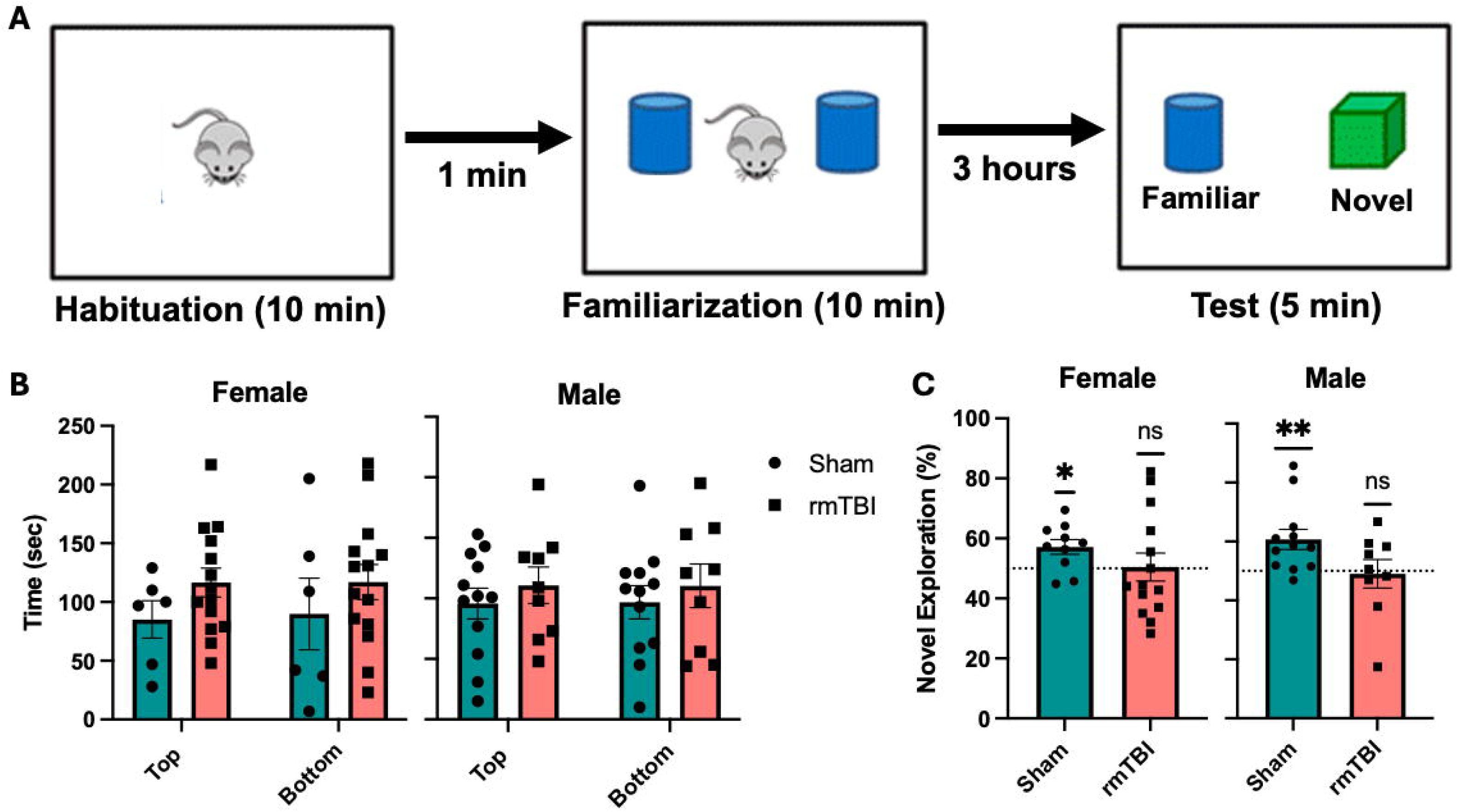
rmTBI causes chronic recognition memory deficits in female and male California mice. (A) NOR schematic. (B) rmTBI female and male California mice spent the same amount of time interacting with objects during the familiarization phase. (C) Sham female and male mice significantly preferred the novel object, while rmTBI female and male mice could not differentiate between the objects. *Wilcoxon Signed Rank test compared to 50%. *p<0.05, **p<0.01, ***p<0.001. All graphs are mean* ± SEM.

### rmTBI increases aggression in male California mice (***Fig 5***)

Aggression was monitored throughout the duration of the study as measured by tail wounds. Despite our use of partial cage dividers to reduce fighting among males, we observed evidence of increased fighting in male rmTBI mice. Males in the rmTBI group were significantly more likely to have tail wounds than controls (Mantel-Cox, χ^2^=7.09, *p*<0.01), suggesting that rmTBI increased aggressive behavior in males as compared to sham controls (Fig 5A). There were no tail wounds in female mice in either group (Fig 5B).

**Figure 5.**
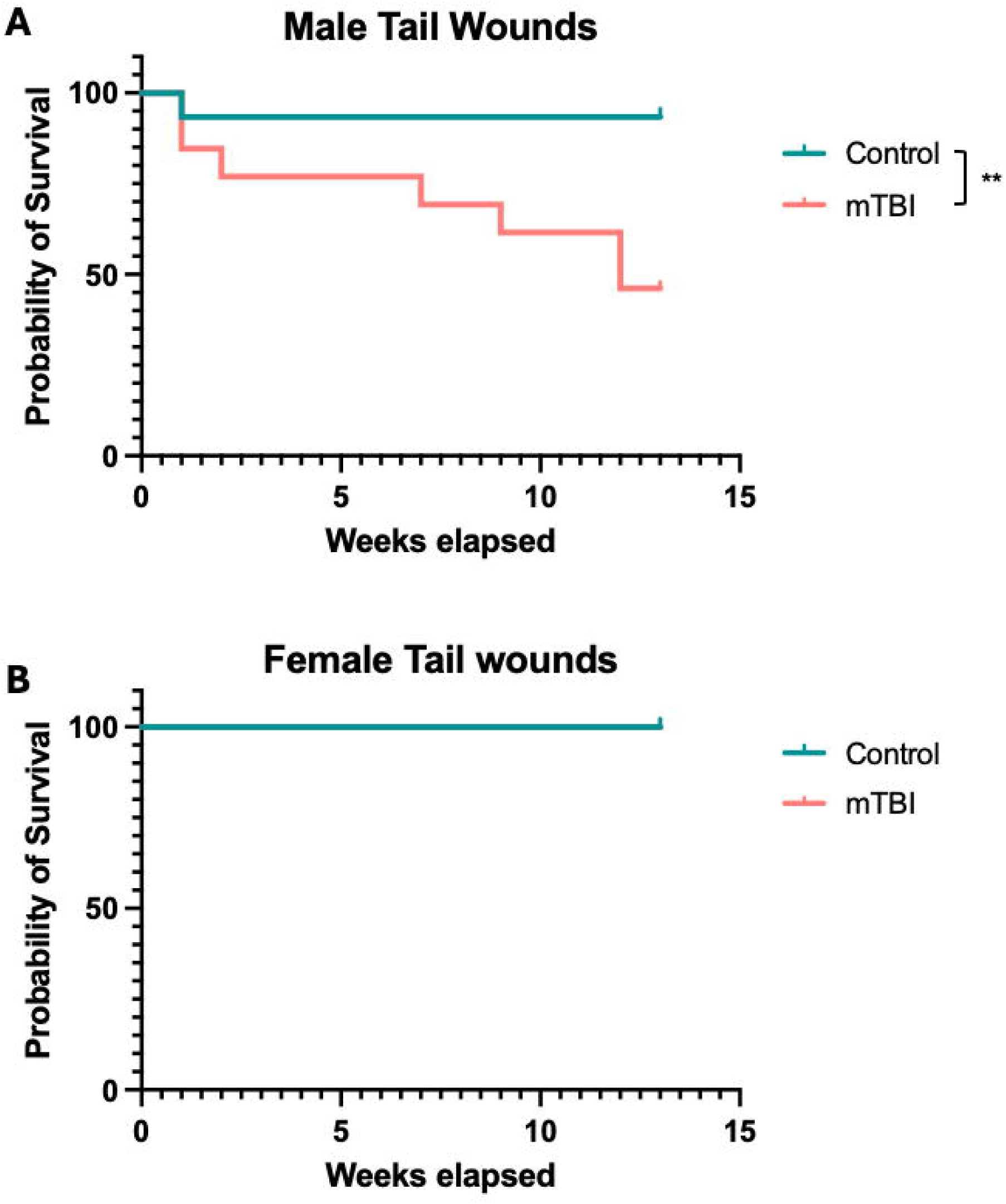
rmTBI increases aggression in male California mice. (A) Males in the rmTBI group were significantly more likely to have tail wounds than controls. (B) There were no tail wounds in female mice in either group. A survival analysis was run based on the detection of tail wounds during daily health checks by animal care staff. *Mantel-Cox. *p<0.05, **p<0.01, ***p<0.001*.

## Discussion

In this study, we adapted an existing rmTBI model^27, 31, 32^ in California mice to investigate the chronic (> 2 months) effects of rmTBI on social and cognitive behavioral outcomes in a species in which both males and females are inherently territorial and aggressive. We found that rmTBI decreased social approach in female California mice whereas no significant difference was observed in males. This mimics previously described sex differences in the effects of social defeat stress^36, 37^. We also found that rmTBI in California mice induced recognition memory deficits on the NOR task across both females and males, a finding that aligns with the previous TBI^38–40^ and rmTBI^41–43^ literature. Interestingly, we also found evidence that rmTBI increases aggressive behavior in male California mice, even though we used caging specifically designed to reduce the impact of home cage aggression in this species^35^.

### California Mice can be used as a Model of rmTBI

While there is a long history of using mice, and particularly inbred strains, in the field of TBI, we are the first to test the effect of injury in the California mouse. For this study we selected a well-published model of rmTBI developed at the Roskamp institute as it was documented to have a short period of posttraumatic apnea, a short recovery of righting reflex, no evidence of skull fractures and no history of major hemorrhage(s) at the time of euthanasia^31, 44–46^. Using the same closed head 5x mild TBI paradigm compared to a single mild injury, investigators found that repeat injury produced more pronounced motor and cognitive deficits^45^ and histological changes^33^, particularly at chronic timepoints. Similar to published results, we found that California mice exhibited an acute rmTBI phenotype, as seen by increased righting time and greater slope of weight loss as compared to sham controls.

We also observed, for the first time, that females develop a persistent deficit in social approach. The chronic recognition deficit observed in both female and male California mice following rmTBI replicates findings from established rodent models^42, 43^, highlighting the translational relevance of this model given that recognition memory impairments are a well-documented consequence of TBI in both preclinical models^38–40^ and human patients^47, 48^. Notably, recognition memory depends on coordinated activity within the medial temporal lobe circuits, particularly interactions between the hippocampus and perirhinal cortex, suggesting that these behavioral deficits may reflect persistent dysfunction in neural circuits supporting memory encoding and retrieval^49, 50^. Furthermore, the fact that there were no differences in interaction with the objects during the familiarization phase suggest that the recognition memory deficit observed is indeed a memory deficit and is not caused by changes in behavior due to environmental or other factors.

In contrast, we observed no differences in puzzle box performance following rmTBI, suggesting that cognitive impairments were not uniformly expressed across behavioral domains. Performance during the puzzle phase, when an obstacle is placed in front of the opening to the dark chamber, engages distributed neural circuits, including the hippocampus and medial prefrontal cortex (PFC), with lesion studies demonstrating that hippocampal damage produces widespread impairments, whereas medial PFC lesions preferentially affect problem-solving performance, particularly when animals encounter novel obstacles^51^. These data suggest that while injury was sufficient to disrupt object recognition, the damage to hippocampus and/or PFC was not severe enough to impair problem solving on the puzzle box.

An advantage of the puzzle box assay is that it provides a relatively rapid assessment of problem-solving ability without requiring extensive training or reinforcement^52^. The puzzle box is considered a task that evaluates problem solving, but it’s possible that other aspects of executive function (e.g., set shifting, decision making, cognitive flexibility) could be affected by rmTBI. Intriguingly, in both males and females, we observed evidence for faster latencies to enter the dark chamber during the training stage. This phase of the puzzle box resembles a light-dark box test, which has been used as an assay for anxiety-like behavior^53, 54^. This suggests that rmTBI may induce increased anxiety-related behaviors across both sexes, but further testing is needed to confirm this.

### rmTBI Causes Sex-Specific Social Behavior Phenotypes in California Mice

Clinical studies commonly report social difficulties after TBI^14, 55–57^, yet preclinical studies have historically focused more on cognitive and sensorimotor outcomes such as gait and balance^57, 58^ or on the interaction between stress and TBI^22–27^. In this study, we examined social behavior using a social interaction task (including both social approach and vigilance) as well as aggression as measured by tail wounds. We adapted our behavioral model based on findings that, following social defeat, California mice have significant increases in social avoidance and vigilance^37, 59^. When same-sex novel California mice are placed into a cage together, they will fight, with one mouse typically dominating the other. In the social defeat task mice are put together for 10 minutes or until the defeated mouse receives 7 bites. Following three trials of social defeat, both female and male mice have a significant and persistent phenotype. Specifically, while both sexes demonstrate social avoidance, the effect is greater in females. Moreover, females, but not males, demonstrate a significant increase in social vigilance^60^. We hypothesized that following rmTBI we would see a similar, if perhaps weaker, social phenotype in both female and male mice. In fact, we observed that following rmTBI female California mice had a significant deficit in social approach whereas this effect was not seen in males. We did not observe an increase in vigilance in either sex. Critically, the female social avoidance behaviors were observed in the absence of any changes in motor behavior with animals traversing similar distances across all tasks. Interestingly, the reduction in social approach for females aligns with clinical observations following TBI, where women have reported higher levels of social isolation^55^ and males experience increased irritability, anger, and aggression^14, 56, 61, 62^.

Another common phenotype of naïve male California mice is aggression. In fact, aggressive behavior by males in the homecage has been identified as a welfare problem in California mice^35^. Moreover, aggression is increased following social defeat. Consistent with these findings, we identified that male, but not female, mice had significant evidence of tail wounds and with a significant increase in wounds in rmTBI mice as compared to sham. In addition, rmTBI male mice weighed significantly less than shams 12 weeks following injury, suggesting that there may be an interaction between fighting, stress, and weight.

California mice are an important model system for studying territorial aggression, in which transient increases in testosterone after winning a fight play a key role in reinforcing aggression. Previous studies on the winner effect focused on comparatively short agonistic interactions with an unfamiliar opponent. Our results suggest that rmTBI may increase the frequency or intensity of aggression among familiar cagemates. This finding resembles previous findings of escalated aggression in which individual bouts of aggression have higher intensity and in which individuals ignore signals of submission that normally trigger the conclusion of aggressive bouts. In rodents, escalated aggression can be induced by social isolation, alcohol, or a prolonged loss of glucocorticoids^63^. While dysregulated aggression has been linked to reduced function of the medial PFC, we did not observe evidence of impaired executive function in the puzzle box. Currently it is unknown how rmTBI impacts social conflict in male California mice. Given that homecage fighting is present in other widely used domesticated mouse strains^64^, our results suggest that other investigators using TBI protocols in mice, regardless of strain or species, should monitor tail wounds as a possible outcome.

### Limitations and Future Directions

This study represents a first of its kind study of rmTBI in the California mouse. Adopting a well-described model in C57/BL6 mice, we identified a social deficit in females and a novel object recognition deficit in both males and females, based on previously published methods. However, the California mouse is significantly larger than the C57/BL6 and the impact site might not have precisely corresponded. The rmTBI model adapted for this study previously targeted the hippocampus and the overlying cortex. California mice are bigger than an average C57/BL6, and, as a result, our injury was more caudal. However, given the diffuse nature of the injury, social and cognitive deficits were observed.

Interestingly, a similar social phenotype (reduction of social approach in the absence of vigilance) observed in this study can be induced by pharmacologically inhibiting oxytocin receptors within the nucleus accumbens^65, 66^. There is growing evidence that oxytocin neurons that promote social approach are concentrated in posterior subregions of the paraventricular nucleus (PVN)^67^. Together, these findings suggest that rmTBI may have stronger effects on oxytocin synthesis in the posterior PVN in female California mice compared to males.

Additionally, while many studies compare single with repeat injury, we only compared sham with rmTBI. Future studies should consider injury location and injury number to better model specific phenotypes related to mild and rmTBI. Additionally, one of the critical findings of this study were that social and cognitive deficits can persist for over two months post-injury. Future studies are critical to determine whether this is a phenotype that is persistent from an early timepoint or if the behavior is dynamic, getting better or possibly worse over time. While this study evaluated a rmTBI phenotype in the California mouse and identified changes in social, cognitive, and aggressive behaviors, the next critical step is to evaluate the interaction between TBI and social defeat. Particularly in situations like contact sports, battlefield conflict or intimate partner violence, the incidence of rmTBI coincides with high stress situations. Social stressors can generate anxiety- and depression-related behaviors that persist for months, similar to the symptoms of stress-induced disorders such as PTSD^68^. Complicating the modeling, individuals can experience high stress before, during, after, or all the above in relation to the time of TBI. Ultimately, we hypothesize that the combination of the rmTBI paradigm with social defeat, regardless of the timing, will result in a unique rmTBI-PTSD-like comorbidity that is highly relevant to the human population. Since we have demonstrated a social avoidance phenotype in females, increased aggression in males, and cognitive deficits across both sexes, we hypothesize that social defeat would exacerbate each of these outcomes as compared to rmTBI or social defeat in isolation.

Importantly, interpretation of sex-related differences in clinical populations, as discussed above, is complicated by psychiatric comorbidities, including PTSD, depression, and anxiety, which can independently influence social and emotional functioning^56, 69^. Furthermore, pre-existing behavioral characteristics and psychiatric conditions may contribute to post-injury outcomes, making it difficult to distinguish behavioral changes directly attributable to TBI from the exacerbation of pre-existing vulnerabilities^70^. Thus, preclinical models that allow for the controlled investigation of sex-dependent behavioral outcomes following TBI and models of social stress both independently and in combination provide an important opportunity to better characterize the contribution of biological sex to post-injury cognitive and social dysfunction.

## Conclusion

This study is the first to evaluate the social and cognitive outcomes of repeat closed head injury in the California mouse. Previous studies using a social defeat model found that females have a greater reduction in social approach than males, but that males become more aggressive. Similarly, we found that over two months following rmTBI in California mice, females experience social avoidance while males demonstrate increased aggressive behavior. We also found that, similar to repeat closed head injuries in the C57/BL6 mouse, rmTBI led to chronic deficits, nearly three months post-injury, in recognition memory. These data support that California mice can be used to model unique social behaviors post-TBI that could inform future therapeutics on social behaviors after injury. Moreover, given the unique social defeat phenotype of California mice, these findings open up the potential for future studies to investigate combinatory effects of rmTBI and social defeat with the goal of developing an ecologically valid model of rmTBI-PTSD.

## Acknowledgements

This material is based upon work supported by the NIH R01 MH135937, National Science Foundation under grant no. 2152260—NSF NRT NeuralStorm, and T32MH112507 NIMH Learning and Memory, Plasticity (LAMP) T32.

## Notes

### Competing Interest Statement

The authors have declared no competing interest.

