## Supplementary figures and images for "Repeat Mild Traumatic Brain Injury Induces Cognitive Deficits and Sex-Dependent Effects on Social Behavior in California Mice"

### Supplemental Figure 1

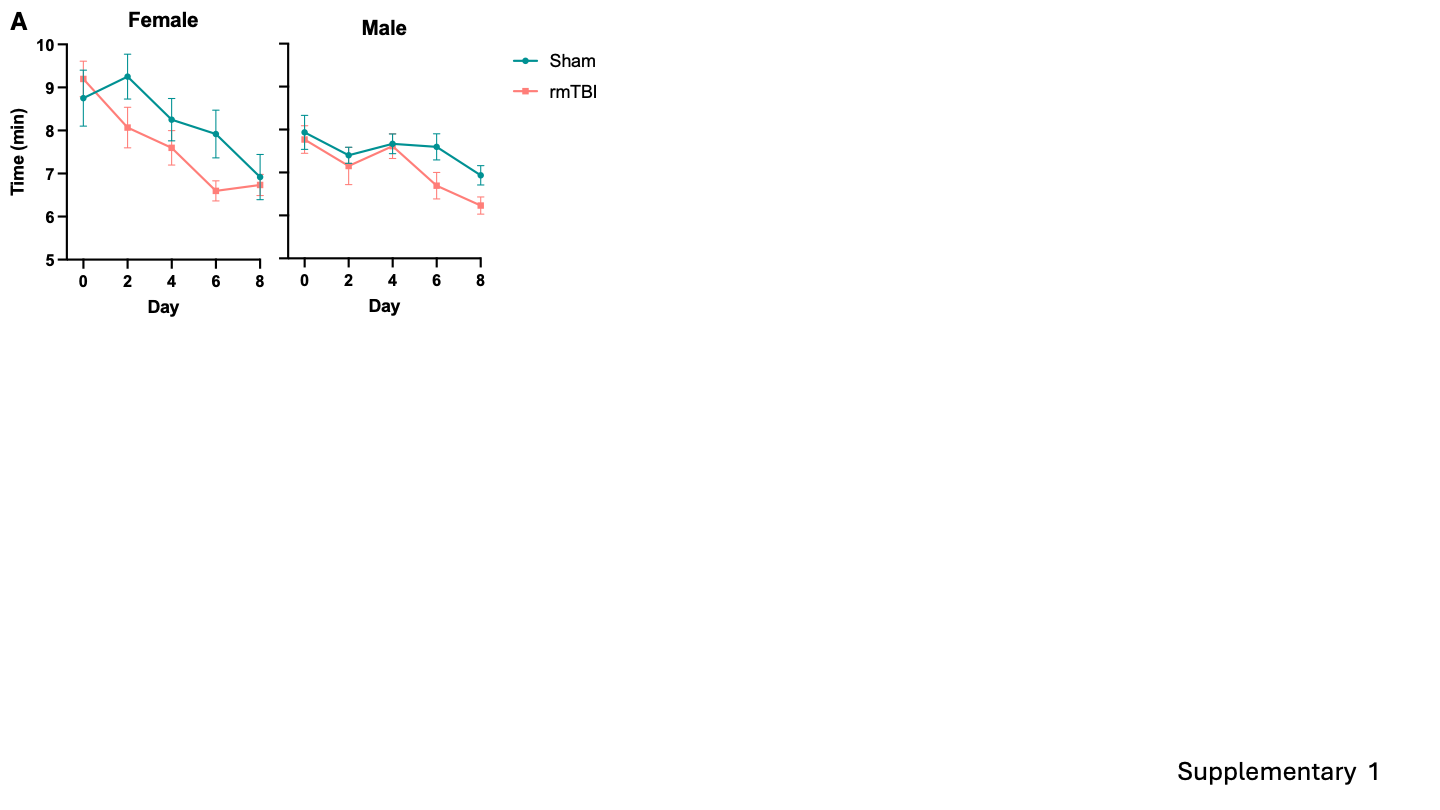
